# popgen: efficient methods for population genetic analysis using the Rust programming language

**DOI:** 10.64898/2026.12.14.773904

**Authors:** Kevin R. Thornton, Dante Dam

## Abstract

We describe a Rust library, `popgen`, that provides efficient data structures and methods for the analysis of genetic variation data. The software currently implements several widely-used summary statistics of such data. We demonstrate that `popgen` provides performances that is comparable to, or better than, existing tools in this domain. `popgen` is open-source and tested extensively against independent implementations found in our test suites as well as by comparison to existing tools such as `scikit-allel` and `tskit`.

## Introduction

Population genetic data analysis typically involves the calculation of statistics that summarize features of variation such as the overall diversity of a sample or the divergence between different sets of samples. Modern large data sets such as the UK Biobank (Bycroft *et al*., 2018) that consist of genotype data for hundreds of thousands of individuals require efficient methods for such calculations.

Several tools exist for the calculation of these statistics. Some are provided as Python packages: `scikit-allel` (Miles *et al*., 2024) provides methods for reading data from VCF and Zarr files and calculating summary statistics. It is no longer maintained and has been replaced by `sgkit` Czech et al. (2025), which works from input contained in VCF Zarr files. `pixy` (Korunes and Samuk, 2021; Bailey et al., 2025) is a command line tool written in Python for processing VCF files that contain both invariant and polymorphic positions. `tskit` (Jeffery *et al*., 2026) provides efficient methods for calculating summary statistics from tree sequences (Wong *et al*., 2024) using algorithms that are linear in the number of edge differences between adjacent trees (Kelleher *et al*., 2016; Ralph et al., 2020). `libsequence` (Thornton, 2003) is a C++ library that provides methods for calculating a large number of summary statistics. This package is no longer maintained, leaving a gap in this area for compiled languages. Pope et al. (2026) describe related tools, including some that focus on a mix of population and statistical genetics. We have focused our discussion on software emphasizing population genetic calculations as that is the primary concern of the tools described here.

Here we present `popgen`, which is a set of libraries for the calculation of population genetics summary statistics from allele count data. `popgen` is written in the Rust programming language and is a replacement for `libsequence` (Thornton, 2003), providing an efficient toolkit written in a compiled language. This toolkit provides efficient methods for calculating common summaries of diversity data. We also provide direct support for input data in `tskit` (Jeffery *et al*., 2026) tree sequence format and basic support for VCF input.

## Materials and methods

### Reproducible computing environments

Rust and Python both provide mechanisms for reproducible computing environments by allowing both the language version and the versions of all required dependencies to be specified. The supplementary information provides the versions used to generate the benchmarks reported here.

### Forward simulations

We used `fwdpy11` (Thornton, 2019) to simulate a population of 10,000 diploids forward in time for 10^5^ generations with no change in population size. `fwdpy11` uses `demes` (Gower *et al*., 2022) to define the details of demographic models. The recombination and mutation rates were both set to 1.2 *×* 10^−8^ per base pair and we varied the simulated genome length to generate data sets with different numbers of trees and variants. Each simulated replicate was saved as a tree sequence for analysis with `tskit` (Jeffery *et al*., 2026). In order to vary the number of sampled genomes, we simplified (Kelleher *et al*., 2018) input tree sequences with respect to varying numbers of sample genomes.

### Coalescent simulations

We simulated a four-population model using `msprime` (Baumdicker *et al*., 2021). The demographic model was specified using `demes` (Gower *et al*., 2022) and is plotted using `demesdraw` (https://github.com/grahamgower/demesdraw) in Figure S1. We simulated 2,500 diploid samples per deme with a recombination rate of 1.2 *×* 10^−8^ per base pair (bp) and a range of sequence lengths from 10^4^ to 10^8^ base pairs. Mutations were applied to each tree sequence at rate 1.2 *×* 10^−8^/bp according to an infinitely-many sites mutation model (Kimura, 1969). The mutated tree sequences were saved to file for later analysis.

### Data sources

We obtained tree sequences from Wohns et al. (2022) from https://zenodo.org/records/5512994 and uncompressed them with `tszip` (https://tskit.dev/tszip/docs/latest/) prior to analysis. We downloaded VCF files for the 1000 Genomes project (1000 Genomes Project Consortium *et al*., 2015) from https://ftp.1000genomes.ebi.ac.uk/vol1/ftp/release/20130502. The last modification time of these VCF files was 2021-03-16.

### Code availability

The source code repository for `popgen` is https://www.github.com/thorntonlab/popgen-oxide. Stable versions are released to https://crates.io, which is the central repository for the Rust programming language. The application programming interface (API) documentation is automatically built for all releases pushed to https://crates.io and is hosted at https://docs.rs/popgen. Like https://crates.io, https://docs.rs is a key resource of the Rust software ecosystem. The repository for all code used for benchmarking and generating figures is https://www.github.com/thorntonlab/popgen-oxide-correctness.

### Example programs

We have written a set of example programs in Rust using `popgen`, found at https://www.github.com/thorntonlab/popgen-oxide-correctness. For single-core analysis of VCF and VCF Zarr files, we wished to measure the time spent in the `popgen` API (the ”compute time”) as well as the total workflow time. There is a strong *a priori* expectation that the compute time should be the same for our different programs, but this was not the case. During development, we found that we could not cleanly separate out time needed by dependencies to parse and validate input data from time spent in our own API. To avoid this issue, we processed the allele data for each locus into an array, and then processed that array using `popgen`. Thus, for VCF and VCF Zarr, the compute time includes the time needed to take an array of alleles at a genomic locus, convert it into counts of those alleles, and grow a data structure of allele counts. The compute time also includes the time needed to calculate statistics from the allele count data structure. We only measured total workflow time for `sgkit` Czech et al. (2025) because that software uses lazy evaluation internally such that IO and compute steps are not separable. For all benchmarks of `sgkit`, we first ran the workflow on an empty VCF Zarr file before starting our benchmark run. This operation triggers the just-in-time compilation of code internal to `sgkit`, which took several seconds on our machines, and eliminates this compilation from our timed run.

For tree sequence input, we include the time taken to traverse the trees as part of the compute time. The implementation of those operations depends on code that is part of `popgen` and cannot be separated from time spent in the Rust and C `tskit` libraries. This definition of compute time also allows direct comparison to the `tskit` Python package.

## Results

### Software architecture

The primary library of `popgen` provides a data structure representing allele counts at single loci for one or more sets of samples. Internally, the data structure is a simple ragged array. We provide implementations of several statistics (see below) that are calculated from this data structure.

We provide an interface for implementing statistics using Rust’s mechanism for specifying the behaviours of types. The mechanism is superficially similar to object-oriented idioms of defining interfaces as classes and having subclasses implement the interface details. These API interfaces allow client code to implement their own statistics if needed without needing to understand any details about the allele count data structures.

Using the same behaviour specification described above, certain statistics are defined to be “composable”, meaning that their values from different regions of the genome may be combined. For example, two values of diversity summed over two sets of sites can be added to produce a new total. This feature enables distribution and reassembly of work in parallel or distributed contexts, without bringing any implementation details into our area of concern. Users will also benefit from Rust’s type-level protections against race conditions and other concurrency pitfalls.

We also provide auxiliary libraries for handling tree sequence input and VCF input formats. We describe these in more detail below.

### Statistics currently implemented

We have implemented several commonly-used statistics that are summaries of the data over variation at individual sites (Table 1). These statistics do not rely on knowledge of the ancestral allele state at a site (that is, they are unpolarised) and all of our implementations account for missing genotype data. Table 1 shows that we have implemented several statistics that are summaries of variation in a single sample set in addition to several statistics that are functions of diversity within and between multiple sets of samples.

**Table 1:** Statistics currently implemented.

| No. sample sets | Statistic | References |
|---|---|---|
| Single | Diversity (*π*) | Tajima (1983) |
|  | Watterson’s *θ* | Watterson (1975) |
|  | Tajima’s *D* | Tajima (1989) |
| Multiple | *F<sub>st</sub>* | Charlesworth (1998); Hudson *et al.* (1992); Weir and Cockerham (1984); Slatkin (1993) |
|  | F2/F3/F4 | Peter (2016) |
|  | Divergence (”*π* between”) | Charlesworth (1998) |

### Handling missing data

Our approach to handling missing data is identical to implemenations found in `libsequence` (Thornton, 2003). When the total number of allele counts varies across loci due to missing data, we modify the standard equations by allowing the sample size to vary across sites. This approach is not unique to `libsequence` and has been used by many other tools, including methods and tools described in Miles et al. (2024); Pope et al. (2026); Ralph et al. (2020); Korunes and Samuk (2021); Bailey et al. (2025).

For example, the mean number of pairwise differences in a sample set can be calculated the sum of heterozygosity over loci:

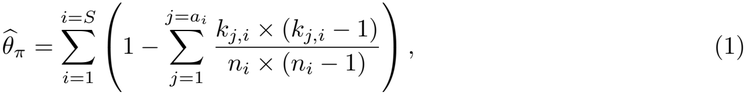

where *S* is the number of sites for which we have allele counts, *a*_*i*_ is the number of alleles at site *i, k*_*j,i*_ is the number of occurrences of the *k*^*th*^ allele at site *i*, and *n*_*i*_ is the sample size (number of non-missing allele calls) at site *i*. Equation 1 precisely follows our implementation, calculating the homozygosity for each allele and summing over its complement.

We implement Watterson’s (1975) estimator of *θ* as:

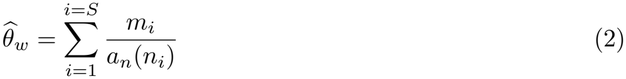

where *m*_*i*_ is the number of alleles present at least once at site *i* minus one and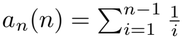, which is the harmonic sum from Watterson (1975) but allowing the sample size to vary across sites. For sites with two alleles, *m*_*i*_ = 1. If all sites have two alleles and no missing data, equation 2 is equivalent to the definition in Watterson (1975) where the numerator is the number of polymoprhic loci in the data. Here, *m*_*i*_ is a simple parsimony estimate of the number of mutations that have occurred at a site.

All statistics in Table 1 are implemented using similar principles.

Data analyses usually report ”per site” values for statistics such as diversity and Watterson’s estimator. For example, the output of equation 1 is divided by the number of sites assayed for variation in the experiment, such as the length of a contig in a reference genome sequence. In general, the denominator (number of sites) depends on the extent of missing data at all sites in the experiment. Such information is not necessarily available to `popgen` when site counts are collected. Our data structures are agnostic to the data source and it is the responsibility of clients using `popgen` to apply approaches such as accessibility masks, D4 data structures (Hou *et al*., 2021), or “all sites” VCF files such as those used by `pixy` (Korunes and Samuk, 2021; Bailey et al., 2025) for handling the normalisation steps.

### Relationship to on-disk input formats

We have designed construction of the `popgen` data structures to be independent of the details of the input data formats. Through a set of companion libraries, we provide basic support for processing VCF records that have been loaded using either the `noodles` (https://crates.io/crates/noodles) or `rust-htslib` (a wrapper for the `htslib` C library Bonfield et al. (2021)) libraries. These utilities perform the necessary parsing and validation steps required to add sites to our primary data structures.

We also support the tree sequence format specified by the `tskit` library (Jeffery *et al*., 2026). This output format is currently used for input and/or output by over 60 software tools (Jeffery *et al*., 2026). Wong et al. (2024) give a high-level description of tree sequences and their relationship to other approaches to representing gene genealogies with recombination. We obtain allele count data using an incremental algorithm over the edge differences between adjacent trees (see Kelleher *et al*., 2016, for an overview of incremental algorithms). Our approach is essentially that of Ralph et al. (2020), who demonstrated how to use incremental algorithms to calculate summary statistics from variation data. However, instead of computing statistics during the traversal, we grow our data structure of allele counts at each variable site given a set of sample nodes and a set of sites in the tree sequence. We then calculate statistics from these allele counts. The implementation of tree sequence processing uses Rust bindings to the `tskit` C library (https://crates.io/crates/tskit) plus Rust code within `popgen` to implement the incremental algorithm details.

### Performance

We have written a set of simple programs to process data stored on disk in commonly-used formats. The programs generate our data structure of allele counts and then calculate summary statistics from the count data. In the following sections we compare the performance of these programs that use `popgen` to performance using other tools.

For the statistics discussed here, all software tools evaluated give the same numeric values for all statistics to within machine precision. We therefore omit detailed descriptions below comparing numerical outputs of the various software.

We focus on two measures of run time performance. First is the performance of an entire work flow, which includes both the time to load data from disk as well as the necessary compute steps. While total work flow time is relevant to real world data analysis, differences between software can be due to differences in how efficiently data are loaded. For example, the tools evaluated here use different libraries for reading data from Zarr files, which could contribute to differences in total work time. Where possible, we also measured the compute time required, excluding the time needed to load data from disk. The compute time is the time required to build necessary data structures from data held in memory (*i*.*e*., after loading from disk) plus the time required to calculate statistics. For example, the compute steps for `popgen` include building the allele count data structure and then traversing that data structure to calculate statistics. For the `tskit` Python library (Jeffery *et al*., 2026), the compute time is the time needed to execute the algorithms described in Ralph et al. (2020) for calculating statistics.

### VCF and VCF Zarr files as input

Figure 1 compares the time required to process input data and calculate genetic diversity of the 1000 Genomes data (1000 Genomes Project Consortium *et al*., 2015). Figure 1a shows performance using a single CPU core. The performance of this task is limited by the speed of retrieving data from disk and varies by orders of magnitude for the software tools we applied. The fastest implementations use the VCF Zarr format (Czech *et al*., 2025). Figure 1a replicates results from Czech et al. (2025), who showed that using the VCF Zarr format for input leads to improved performance. The fastest implementation (in overall work flow time) is written in Rust using the `zarrs` library (https://crates.io/crates/zarrs) and `popgen` to process VCF Zarr input and `popgen` to calculate diversity. The slowest implementations are `scikit-allel` (Miles *et al*., 2024), which is a Python package with some performance-critical code written using Cython (https://www.cython.org), and a program using `popgen` and the Rust `noodles` library to process VCF records.

**Figure 1:**
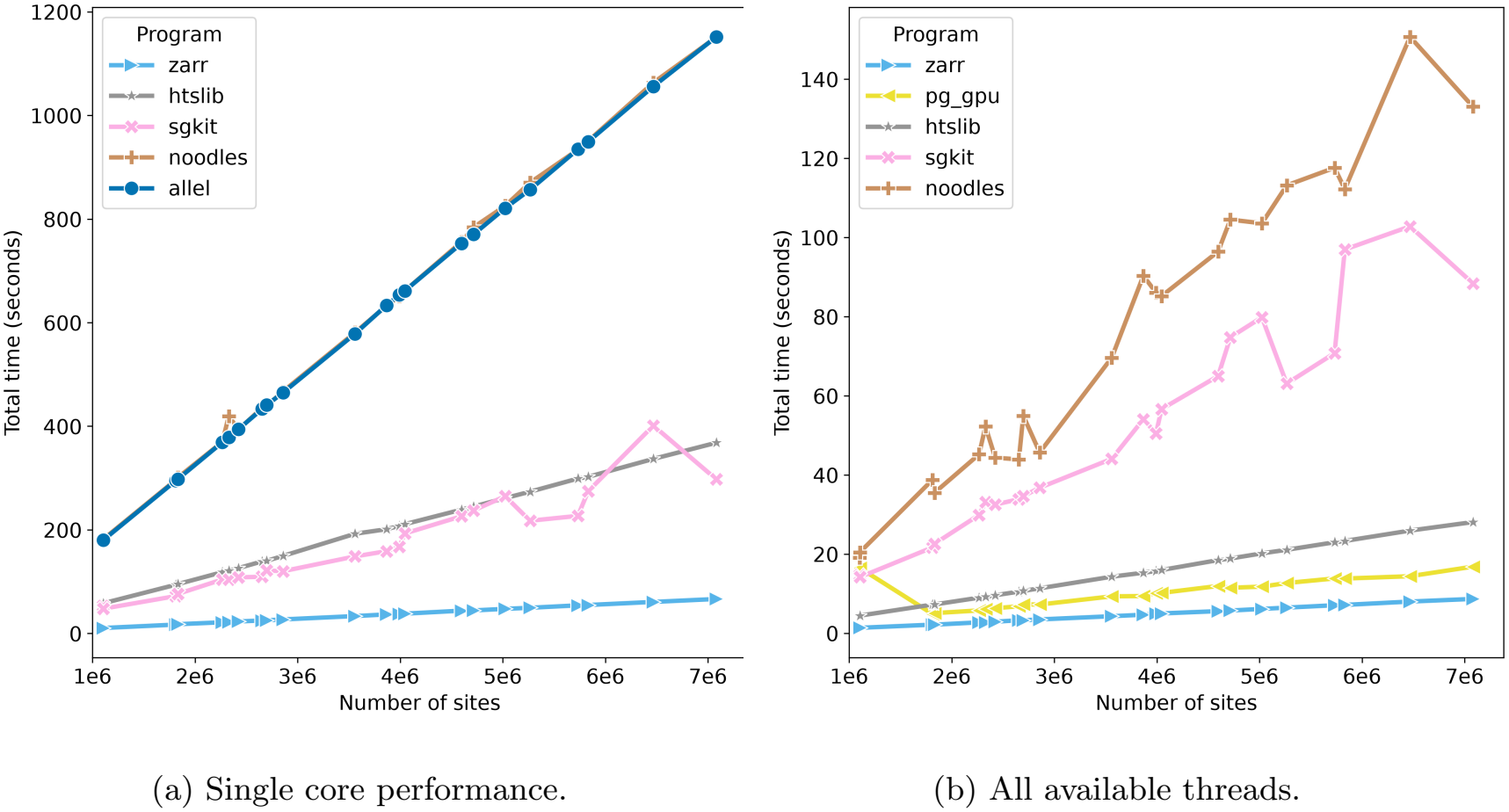
Time to calculate diversity from VCF (Danecek *et al*., 2011) and VCF Zarr (Czech *et al*., 2025) genotype matrices from the 1000 Genomes dataset (1000 Genomes Project Consortium *et al*., 2015). The elapsed time includes the time required to process the input file through obtaining the final value of the summary statistic. Each input file corresponds to a chromosome and the number of variable sites in each input file is indicated on the x-axis. The `sgkit`, `pg_gpu`, and `Zarr-based` labels in the legend refer to software reading data from a VCF Zarr. All other tools read from a VCF file. a.) Run time using only a single CPU core. b.) Run time when using all 32 available CPU threads. Note the order of magnitude difference in the y-axis scale between the two panels.

Figure S2 shows the compute time required for the single-core implementations from Figure 1a. By design, all implementations using `popgen` show the same timing results and are marginally faster than `scikit-allel` (which uses `numpy`, https://numpy.org, to achieve high performance). Comparing Figures 1a and S2 shows that differences in workflow time are due to differences in IO and parsing speed. For example, the Rust `htslib` library is five to six times faster at loading and processing VCF records than `noodles` (which shows approximately identical performance to `scikit-allel`). For all examples using VCF input, the total time is dominated by the IO and parsing steps. When VCF Zarr files are used for input, the compute time dominates the total run time, resulting in the smallest total workflow times in Figure 1a.

Both VCF and VCF Zarr files are amenable to analysis using parallel computation. Coupling a compressed VCF file with an index file allows for pseudo-random access which enables splitting up analysis by genomic region. VCF Zarr files are fundamentally array-like in their layout on disk, allowing even more efficient pseudo-random access to specific genomic regions. Figure 1b shows the performance when using all available threads. Execution times drop by an order of magnitude compared to Figure 1a. VCF Zarr input again outperforms VCF, and the range of workflow performance across tools again varies by multiple orders of magnitude. The rank orders of performance from slowest to fastest are the same as Figure 1a with one exception – `htslib` is faster than `sgkit`. The GPU-accelerated toolkit `pg_gpu` (Pope *et al*., 2026) is the second fastest in Figure 1b, coming in slightly slower than our parallel-CPU implementation based on VCF Zarr files.

### Tree sequences as input

Figure 2 compares the time taken by `popgen` and the Python `tskit` package (Jeffery *et al*., 2026) to load a tree sequence (Wong *et al*., 2024) from a file and calculate nucleotide diversity. Figure 2a shows performance on tree sequences simulated forwards in time using `fwdpy11` (Thornton, 2019). The two tools show nearly identical performance (differences are on the order of 10^−3^ seconds) and there are no consistent differences with respect to either sample size or sequence length. Figure 2a is based on a single simulated replicate per point. Figure 2b compares the performance of our software to `tskit` when applied to tree sequences inferred from human SNP data (Wohns *et al*., 2022). As with the simulated data, the two tools show nearly identical performance.

**Figure 2:**
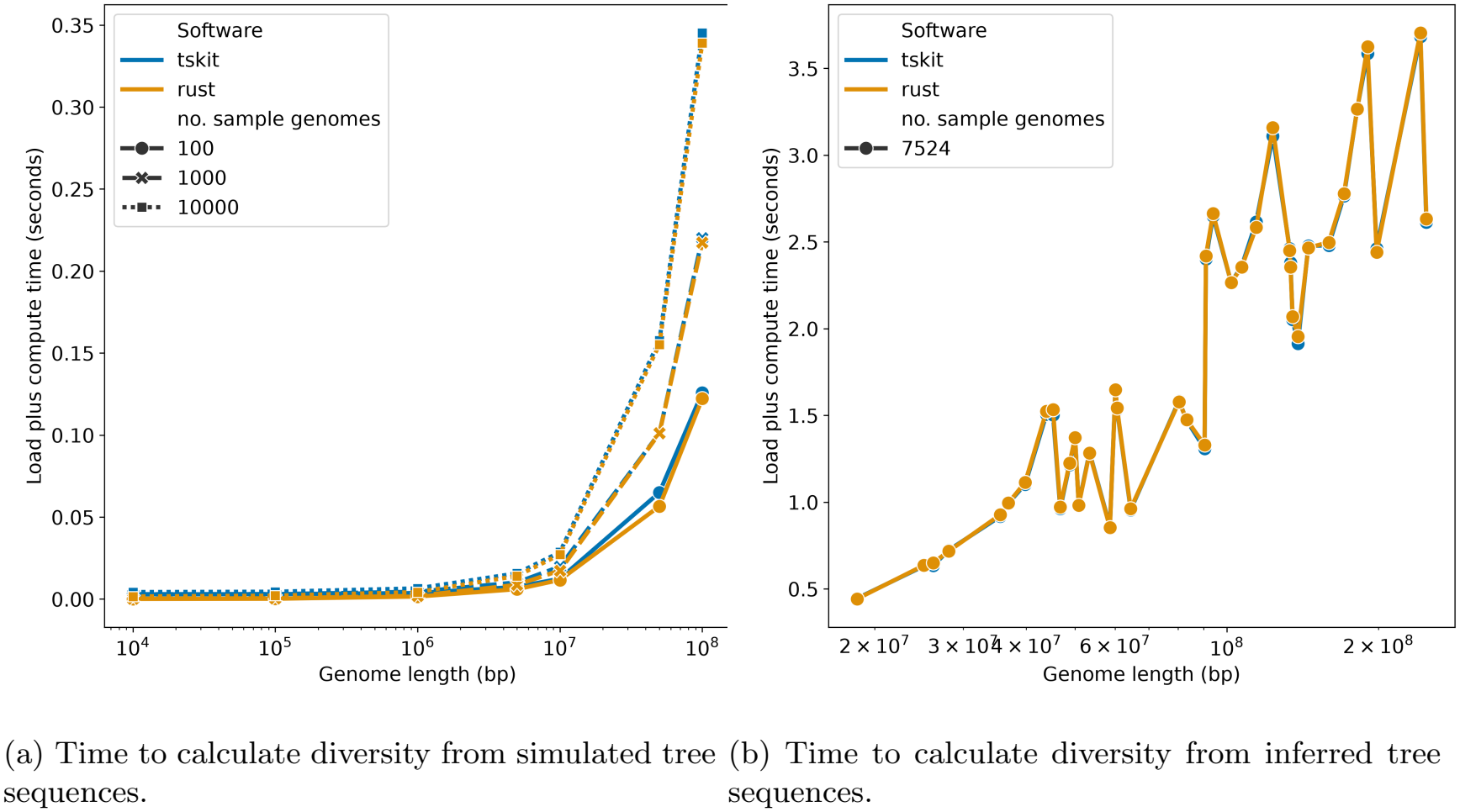
Performance of diversity calculations from tree sequence input. Run times include the time to load a tree sequence from file. The label `rust` refers to `popgen` and `tskit` refers to the Python interface to that software (Jeffery *et al*., 2026). a.) Performance on data simulated using `fwdpy11` (Thornton, 2019). b.) Performance on tree sequences inferred from human SNP data by Wohns et al. (2022).

The results in Figure 2 are dominated by the time taken to load and validate the contents of the tree sequence data structure. Figure S3 plots the same data, but omitting the time to load the file. On simulated data, `tskit`’s Python library and our Rust tool show nearly identical performance. However, `tskit` is consistently a fraction of a second faster when processing tree sequences inferred from human SNP data (Figure S3b).

Figure 3 compares `popgen` to `tskit` in the time taken to calculate various “F” statistics. Our implementations follow definitions given in (Peter, 2016). The run times include the time required to load the tree sequence from a file. As we observed with diversity (Figure 2), the two tools show comparable performance. The maximal run time difference observed is for the F3 statistic, where `tskit` is approximately one-tenth of a second faster. Figure S4 plots the compute times for the same data (with the time to load from a file excluded) and shows that the differences are at the compute steps rather than the time needed to load data.

**Figure 3:**
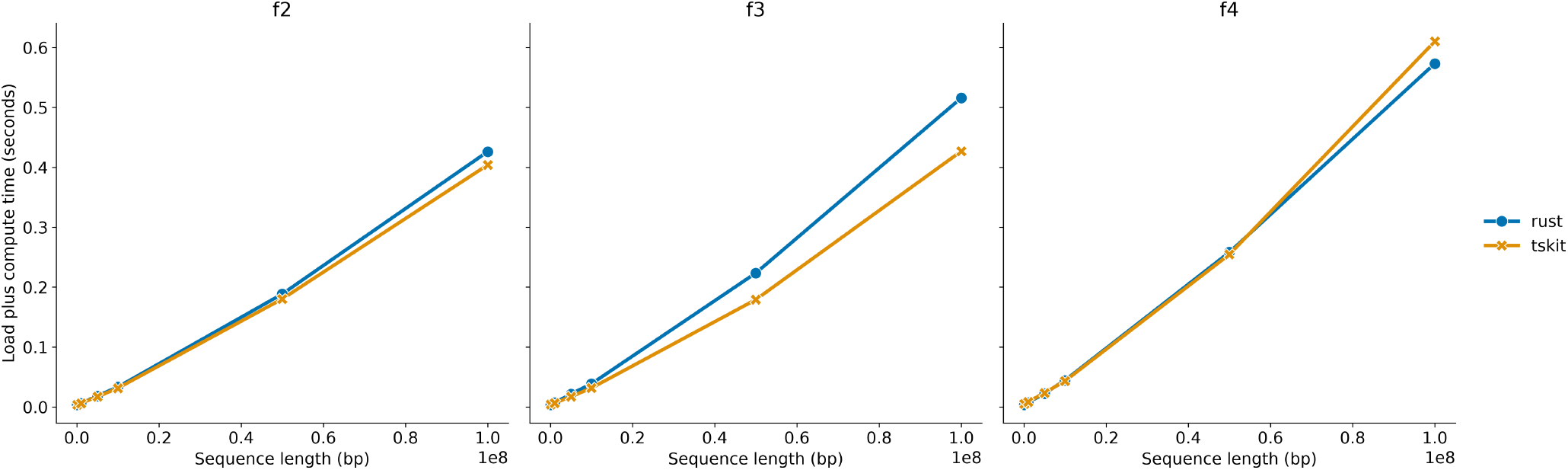
Performance calculating F2, F3, and F4, statistics following Peter (2016) on files containing tree sequences simulated with `msprime` Baumdicker et al. (2021). Run times include the time required to load a tree sequence from a file. The label `rust` refers to `popgen` and `tskit` refers to the Python interface to that software (Jeffery *et al*., 2026)variant.

### Development model

`popgen` is developed using an open-source model where changes to the code base are submitted as “pull” requests by contributors to merge changes into the main development branch. These pull requests trigger a pipeline that enforces project-wide coding standards and runs the project’s test suite. These pipelines run on the Linux operating system for x86 and 64 bit ARM processors as well as for Apple Computers ARM processors. Internally, the test suite contains naive implementations of all statistics that we have currently implemented (Table 1). These implementations are independent from those found in the public interface and are written without regard for efficiency.

Testing also involves a Python package implemented in Rust using `pyo3` (https://crates.io/crates/pyo3). This Python package uses `tskit2tskit` (https://crates.io/crates/tskit2tskit) to facilitate data sharing between Python and Rust. A test suite associated with the Python package generates data using `msprime` (Baumdicker *et al*., 2021), which is then used to compare results from our software to statistics implemented in the `tskit` Python library (using the approaches described in Ralph *et al*., 2020). We use `uv` (https://docs.astral.sh/uv/) to ensure a reproducible Python testing environment. This package allows us to directly compare our calculations to other tools distributed as Python packages. Currently we test against `tskit` (Jeffery *et al*., 2026) and `scikit-allel` (Miles *et al*., 2024).

The Rust software ecosystem allows for several features that aid development and streamline submitting pull requests. The project configuration for `popgen` specifies the version of the Rust compiler used for development. Further, all dependencies for all supported platforms are fully specified down to precise version numbers. (The build system manages automatically installing and compiling these dependencies as needed.)

## Discussion

### Performance

For both single-core and parallel work flows, our benchmarks indicate that `popgen` is competitive with existing tools both when we measure total work flow time (time to read data from files plus compute time) and compute time on its own (Figures 1, 2, and 3). For VCF and VCF Zarr input, we were able to achieve the fastest work flows with programs written entirely in Rust using `popgen` (Figure 1). However, the time required to read data from disk and to parse that data is the biggest contributor to variation in performance across software (compare Figures 1 and S2). The VCF Zarr results in the fastest work flows in Figure 1 because that format is the more efficient at loading data than the compressed VCF files (also see Czech *et al*., 2025). Further, our example programs written in Rust outperformed `sgkit`, which also uses VCF Zarr input. This result is at least partially due to our program being purpose-built to obtain the allele count data as quickly as possible. Our example programs incurred no additional overhead. In contrast, `sgkit` relies on several dependency packages to load data sets from Zarr files and to schedule work. Finally, we have analyzed a relatively small data set in Figure 1 (approximately 2500 diploid samples) and (Czech *et al*., 2025) shows that performance benefits of VCF Zarr plus `sgkit` become apparent on larger data sets.

It is important to note a caveat when comparing `popgen` to `pg_gpu` (Pope *et al*., 2026). Figure 1b shows that our program written in Rust outperforms that GPU-accelerated software `pg_gpu`, but this result is unlikely to hold in general. The performance of `pg_gpu` will depend on a complex interaction between CPU speed, memory bandwidth, the speed of transfer between CPU and GPU memory, and finally on the GPU speed itself. We obtained the results in Figure 1b using an NVIDIA Titan V GPU with 8 gigabytes of memory. This device is several generations older than the hardware used by Pope et al. (2026) for their benchmarks. We also note that `pg_gpu` makes a fundamentally different, and more computationally expensive, design decision compared to `popgen`. They calculate the entire genotype matrix rather than the more compact array of allele counts at each site.

Figures 2 and S3 show that `popgen` is competitive with `tskit` for calculating statistics that are functions of allele counts over variable sites. When processing tree sequence input, the two tools share common implementation concepts but differ in key details. Both make use of incremental algorithms acting on the edge differences between adjacent trees (Kelleher *et al*., 2016) to efficiently update relevant statistics. For each variable site in a tree, `tskit` consumes the allele counts at each site, immediately applying a summary function to update the statistic of interest (Ralph *et al*., 2020). Our implementation differs in that we add the allele count data to our ragged array data structure. After accumulating the allele count data over sites, we traverse the count data structure with the summary function to calculate the statistic. Our implementation thus requires extra memory on the order of the number of variable sites times the average number of alleles per site. The application of the summary function to the count data is extremely fast, *≤* 10^−3^ seconds on the machine used to generate Figures 2 and S3. Our design pays dividends when multiple summary statistics are needed; we only traverse the tree sequence once, and can re-use the count data, so subsequent summary statistics are obtained quickly.

## Conclusion

`popgen` provides an efficient API for analyzing allele count data. It is intended to replace the deprecated `libsequence` (Thornton, 2003), providing similar functionality for compiled languages. We have chosen to develop `popgen` in Rust, but the tools are compatible with any language that can interface with C function calling conventions. `popgen` can also be used in interpreted languages such as Python and R via tools such as `pyo3` (https://crates.io/crates/pyo3) and `extendr` (https://extendr.rs/), respectively.

### Future directions

Future versions of `popgen` will include support for tracking the ancestral state over sites, which is required for statistics such as Fay and Wu’s (2000) *H*. We also plan more general API support for statistics involving multiple sample sets and to support calculation of statistics related to haplotype homozygosity (*e*.*g*., Voight *et al*., 2006) and linkage disequilibrium.

## Supporting information

None

## Acknowledgements

We thank Aaron Ragsdale and Jerome Kelleher for discussion during the course of this work.

