## Supplementary material for "popgen: efficient methods for population genetic analysis using the Rust programming language": None


### Supporting Information

### Methods

#### Software ecosystem details

We used Rust version 1.97.1 and Python version 3.12.11. The example programs that we wrote for all performance evaluation enforce these versions via configuration files for each language.

#### Software version details

| Software | Version | Reference | Brief description |
| --- | --- | --- | --- |
| fwdpy11 | 0.24.7 | Thornton (2019) | Forward simulation |
| msprime | 1.4.2 | Baumdicker *et al.* (2021) | Coalescent simulation |
| demes | 0.2.3 | Gower *et al.* (2022) | Definition of demographic models for simulation |
| tskit | 1.0.3 | Jeffery *et al.* (2026) | Calculation of summary statistics |
| scikit-allel | 1.3.13 | Miles *et al.* (2024) | Calculation of summary statistics |
| pg-gpu | 0.1.1.dev181+gda6beb84a | Pope *et al.* (2026) | Calculation of summary statistics |
| sgkit | 0.8.0 | Czech *et al.* (2025) | Calculation of summary statistics |

Table S1: Python software used for benchmarking workflows.

Our Rust programs made use of `noodles` version 0.111.0, `rust-htslib` version 1.0.1, `zarrs` version 0.23.13, and `tskit-rust` version 0.16.3.

Our repository of example programs used for benchmarking enforces the use of these versions for both languages.

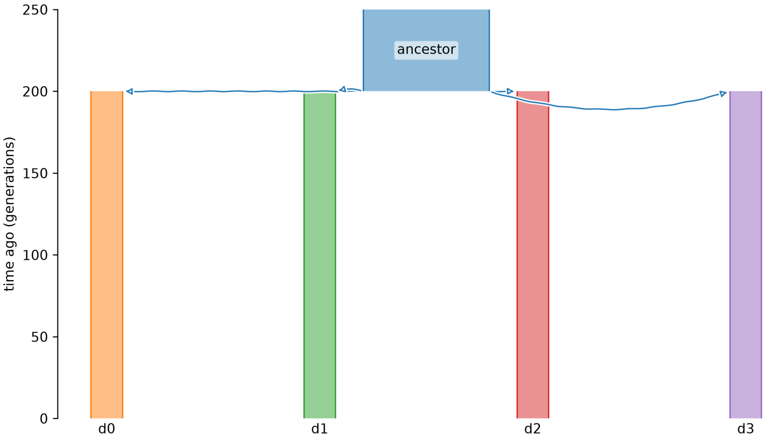


Figure S1: Four-deme model used for simulation. Four contemporary populations of 2,500 diploids each descend from a single ancestral population of 10,000 diploids 200 generations ago.

### Figures

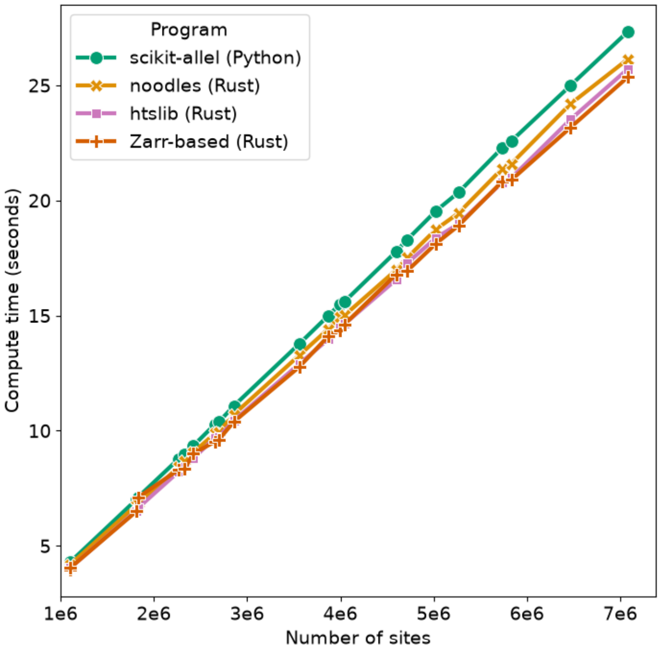


Figure S2: Compute time required to calculate diversity from a VCF or VCF Zarr file.

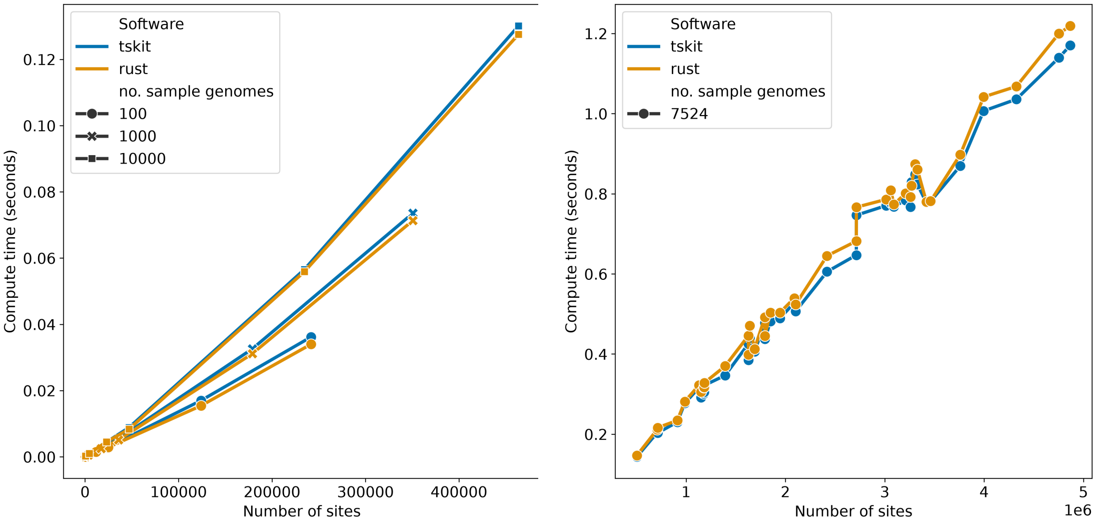


(a) Time to calculate diversity from simulated tree sequences.

(b) Time to calculate diversity from inferred tree sequences.

Figure S3: Performance of diversity calculations from tree sequence input, excluding the time required to load the tree sequence from a file. The results are based on the same data as Figure 2.

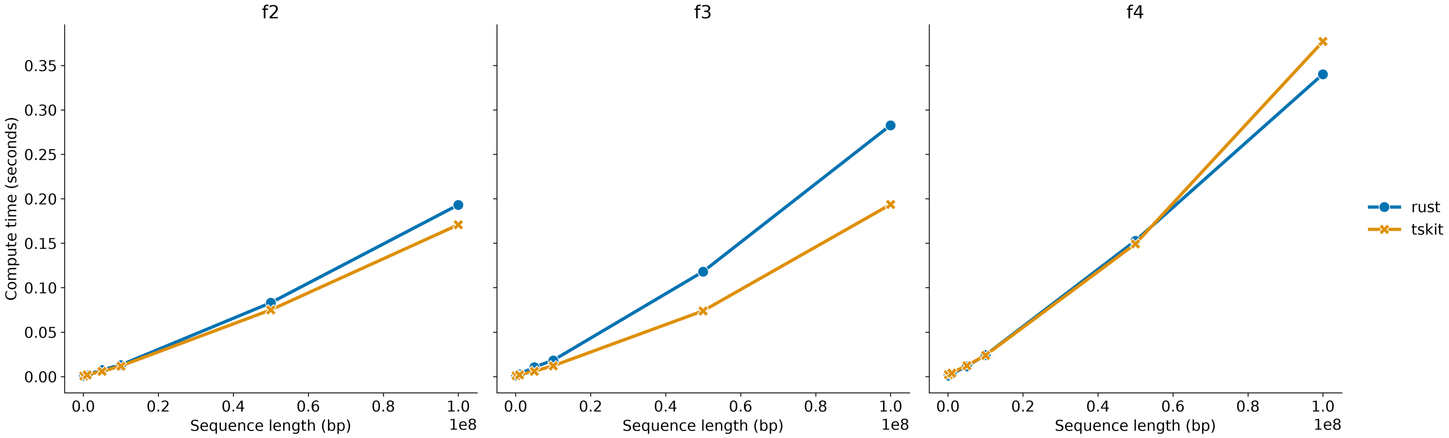


Figure S4: Compute performance calculating F statistics from tree sequence input simulated using `msprime`. The data are identical to that in Figure 3 except that the time to load the tree sequence from a file has been excluded.
